# Niche differences promote ecosystem multifunctionality through direct and biomass-mediated effects

**DOI:** 10.64898/2026.12.04.771311

**Authors:** Xiangyu Liu, Oscar Godoy, Caroline Daniel, Noémie A. Pichon, Seraina L. Cappelli, Tosca Mannall, Thu Zar Nwe, Hugo Vincent, Louisa C. Neubauer, Nadia I. Maaroufi, Eric Allan

**Affiliations:** Institute of Plant Sciences (IPS), Bern University, Bern, Switzerland; Estación Biológica de Doñana (EBD-CSIC), Sevilla, Spain; Institute of Ecology and Evolution, University of Bern, Bern, Switzerland; Swiss Federal Research Institute WSL, Birmensdorf, Switzerland; Swiss Federal Research Institute WSL, Davos Dorf, Switzerland; Department of Soil and Environment, Swedish University of Agricultural Sciences (SLU), Uppsala 750 07, Sweden; Oeschger Centre for Climate Change Research, University of Bern, Bern, Switzerland; Centre for Development and Environment, University of Bern, Bern, Switzerland

## Abstract

Stabilizing niche differences underlie coexistence and can increase biomass production, but whether they also promote ecosystem multifunctionality remains unknown. They could promote multifunctionality directly if the differences in resource use or microbial associations among plant species that give rise to niche differences also increase nutrient cycling or reduce enemy attack. Higher multifunctionality in niche differentiated communities could also arise indirectly, because higher biomass leads to higher levels of multiple functions. We used empirically estimated species’ intrinsic growth rates and interaction coefficients to assess coexistence mechanisms in multispecies communities, from a 10-year biodiversity-functioning experiment that manipulated plant species richness, nitrogen and pathogens. We then related coexistence mechanisms to multifunctionality calculated from ten above- and belowground functions measured in this long-term experiment. Niche differences increased ecosystem multifunctionality consistently across nitrogen addition and pathogen reduction treatments. Their effects on aboveground functions were primarily direct. Mixtures with greater niche differences produced more aboveground biomass, experienced more herbivory but had lower foliar pathogen infection. Belowground functions were both directly and indirectly affected: increased aboveground biomass in niche-differentiated communities increased soil respiration, acid phosphatase activity and soil organic matter. However, direct effects of niche differences on functions other than biomass and biomass-mediated cascading effects changed with nitrogen addition and pathogen reduction. Our results provide a way to mechanistically link biodiversity change to ecosystem functioning and show multiple pathways by which stable coexistence results in higher ecosystem multifunctionality.

## Introduction

The accelerating global biodiversity decline calls for a more integrated understanding of how the processes maintaining species coexistence are linked to ecosystem functioning (*1–3*). This integration is possible if the conditions for coexistence also lead to high functioning, meaning that we could use coexistence models to predict the gain in ecosystem functioning in diverse communities. Recent studies have shown that this can be true empirically, as ecosystem functioning tends to be higher, when species are predicted to coexist in diverse communities (*3–5*). Coexistence in two-species communities occurs when stabilizing niche differences, which cause species to limit themselves more than they limit others, are stronger than the competitive ability differences, which measure competitive imbalances between species (*6*, *7*). In multispecies communities, indirect interactions, where one species alters another by changing the abundance of a third species, can also expand the opportunities for coexistence (*8*, *9*). Attempts to link coexistence predictions to functioning have so far focused on biomass production, or individual functions such as decomposition rate and beta-glucosidase activity (*3*, *10*), only a few studies have begun to consider effects on multiple ecosystem functions (ecosystem multifunctionality) (*4*, *5*). However, all these approaches, and most of the biodiversity-multifunctionality research, rely on overall indices and ignore links between functions, for instance changes in plant biomass can alter microbial activity, with consequences for soil respiration and carbon accumulation (*11–13*). This is critical if we are to use coexistence models to predict ecosystem functioning, as we need to know whether coexistence-functioning relationships operate largely independently across functions or arise indirectly through cascading effects from one function to another.

Coexistence mechanisms may therefore influence ecosystem functioning through both direct and cascading effects. Biomass production is a direct measure of plant performance and is therefore expected to increase when stable coexistence allows multiple species to persist, in particular, higher niche differences and/or lower competitive ability differences should increase biomass production by promoting complementarity effects (*3*, *10*). However, biomass production can also increase when high-biomass species dominate multispecies communities, suggesting that competitive ability differences may increase biomass production via selection effects, even though they reduce coexistence (*10*). Recent studies also suggest that indirect interactions such as competitive intransitivity (the rock-paper-scissors intransitive competition loop) can enhance biomass production and ecosystem multifunctionality in experimental mesocosms (*4*, *5*). Changes in biomass production may then cascade into other ecosystem functions because higher primary production increases carbon inputs and energy flow into above- and belowground food webs (*14–16*). For example, higher aboveground biomass can support higher arthropod biomass, soil microbial activity and carbon storage, and soil food web multifunctionality (*14*, *15*, *17*, *18*).

Coexistence mechanisms may also directly influence ecosystem functions, independently of biomass. For example, higher niche differences may allow coexistence of species that differ greatly in litter quality, phenology, defense traits or associations with natural enemies (*19*). These differences may influence individual ecosystem functions, including decomposition, soil feeding activity, herbivory and pollination. For instance, variation in litter quality can enhance decomposition (*19*), and diverse plant communities can support diverse pollinators by providing diverse floral resources, promoting pollination (*20*). Similarly, competitive ability differences may shift dominance towards species with particular functional traits, which disproportionately shape litter quality, root exudation, microclimate or trophic interactions, for instance competitively superior plant species can stimulate microbial production of hydrolytic enzymes (*21–23*). Indirect interactions might also have biomass independent effects on functioning, if they promote coexistence of species with particular functional traits (*24*), however, this remains largely unknown. Because coexistence-functioning relationships likely involve both direct and cascading effects, detailed experiments linking coexistence mechanisms and multiple functions are needed to decipher these alternative pathways.

Global change factors, particularly changes in resource availability and enemy pressure, can modify coexistence mechanisms, ecosystem functions and coexistence-functioning relationships (*10*, *25*, *26*). For example, nitrogen enrichment often reduces plant diversity and ecosystem functioning (*27*, *28*), likely reducing niche differences and increasing competitive asymmetries (*29*). Such changes may weaken the positive effects of niche differences on biomass production, while strengthening the effects of competitive ability differences, especially when nitrogen favors the dominance of resource-acquisitive species (*28*). The increased biomass production in response to nitrogen fertilization may further alter biomass-mediated cascading effects, e.g., by increasing foliar pathogen infection through increased host biomass and nitrogen content (*30–32*) or by increasing soil feeding rate through higher carbon inputs (*15*). Natural enemies may also alter direct effects of coexistence mechanisms on ecosystem functioning. For instance, foliar pathogen infection can change leaf chemistry in ways that attract or deter herbivores (*33*, *34*), potentially altering the direct link between niche differences and herbivory. Clarifying how resource availability and natural enemies modify coexistence-functioning relationships, and identifying which links are more labile, will improve our ability to predict how ecosystem functions may decouple from biodiversity as global change accelerates.

Here, we evaluate how coexistence mechanisms translate into multiple above- and below-ground ecosystem functions directly and through biomass-mediated cascading effects under varying environmental conditions in the PaNDiv experiment, a 10-year grassland biodiversity-functioning experiment manipulating plant species richness, nitrogen enrichment and foliar fungal suppression (via fungicide spraying) (*35–38*). We first used a phytometer experiment to obtain estimates of intrinsic growth rates and pairwise interactions coefficients for PaNDiv species (*39*). We then coupled these estimates with population models to assess coexistence mechanisms (structural niche and competitive ability differences, and indirect interactions) for 120 four- and eight-species communities in the PaNDiv experiment, based on their sown species composition (*40–42*). We next related coexistence mechanisms to ten above- and below-ground ecosystem functions ranging from primary production, energy transfer across trophic levels, microbial activity to biogeochemical cycling (Table 1) (*36*), measured on these plots. We first estimated the extent to which four- and eight-species mixtures produced higher ‘ecosystem multifunctionality’ than expected from monocultures, using a threshold approach (*43*) and net diversity effects (*44*) to test the hypothesis that biomass production and multifunctionality will increase more in diverse communities with greater niche differences and indirect interactions, and/or lower competitive ability differences (Hypothesis 1; Fig. 1). We then used structural equation models (SEMs) to evaluate whether coexistence mechanisms also affected other functions through biomass-mediated cascading effects, predicting that an increase in biomass in diverse communities will cascade into increased energy flow and fluxes across trophic levels (Hypothesis 2; Fig. 1). Note that structural equations models and structural stability do not come from the same type of models. Finally, we hypothesized that nitrogen addition and foliar fungal suppression will weaken direct and biomass-mediated coexistence-functioning relationships by allowing communities with lower niche differences to maintain high biomass production (Hypothesis 3). Our study therefore helps explain when and why diverse communities sustain multiple ecosystem functions across environmental contexts.

**Fig. 1.**
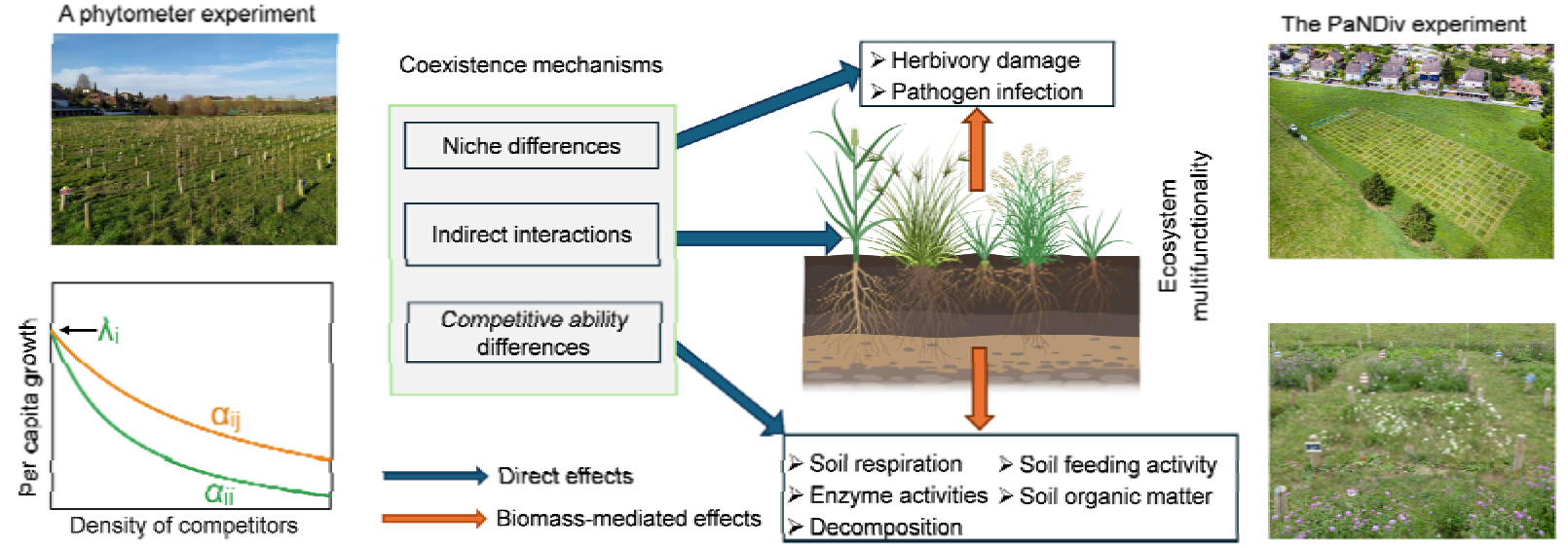
Linking coexistence mechanisms in multispecies communities to ecosystem functioning through direct and biomass-mediated pathways. Empirical framework linking structural species coexistence mechanisms, calculated using species’ intrinsic growth rates (λ_i_) and interaction coefficients (α_ii_ and α_ij_) estimated in a phytometer experiment conducted in the field, to ecosystem functions measured in the PaNDiv experiment. Coexistence mechanisms comprise niche differences, competitive ability differences and the contribution of indirect interactions to coexistence. Coexistence mechanisms relate to above- and belowground functions independently even though functions are connected (indicated by the blue arrow) and/or influence above- and belowground functions via biomass-mediated cascading effects (indicated by the orange arrow). We hypothesize that communities that stably coexist (greater niche differences and indirect interactions, and/or lower competitive ability differences) have higher biomass production (aboveground and root biomass) and some other ecosystem functions, therefore higher multifunctionality.

**Table 1.** Ecosystem functions measured in the PaNDiv experiment. These functions spanning from primary production (aboveground biomass and root biomass), transfer of energy to higher trophic levels (foliar fungal infection, herbivory damage and soil feeding activity), microbial activity (soil respiration, beta-glucosidase and acid phosphatase), to biogeochemical cycling (decomposition rate and soil organic matter). A detailed description of measurements of functions is presented in the supplementary method.

| Ecosystem function | Num. measures | Time of measurement | Methods |
|---|---|---|---|
| Aboveground biomass | 9 | 2017-2024 | Mean across years |
| Herbivory damage | 4 | 2019-2022 | CWM of herbivory |
| Pathogen infection | 7 | 2019-2024 | CWM of infection |
| Root biomass | 1 | 2017 | soil cores |
| Soil respiration | 1 | 2018 | Li-6400 soil CO2 flux chamber |
| Soil organic matter | 1 | 2017 | Loss-on-Ignition |
| Soil feeding activity | 2 | 2018, 2022 | Bait-lamina strips |
| Beta-glucosidase | 5 | 2017, 2018 | Method in Tabatabai (1994) (*72*) |
| Acid phosphatase | 5 | 2017, 2018 | Method in Tabatabai (1994) (*72*) |
| Decomposition rate | 1 | 2021 | Tea bag |

## Results and discussion

### Linking coexistence mechanisms and ecosystem multifunctionality

Following previous studies, we quantified ecosystem multifunctionality as the number of functions exceeding a given threshold (*36*, *43*, *45*). To quantify the multifunctionality gain in mixtures relative to monocultures and to correct for the influence of particular species (sampling species), we calculated multifunctionality for each four- and eight-species plot using the net diversity effects of ten individual ecosystem functions measured in each plot (*44*). We then tested links between coexistence mechanisms and multifunctionality gain using a multigroup SEM across four treatments (nitrogen × fungicide), for each threshold, separately. To test whether individual paths differed among treatments, we compared models in which a given path coefficient was estimated separately for each group with models in which that coefficient was constrained to the same across treatments (details in method).

At lower multifunctionality thresholds, we found that mixtures with higher niche differences, and/or with stronger competitive ability differences, exhibited greater gain in multifunctionality, than mixtures with lower values of these coexistence mechanisms (Fig. 2; Table. S1). Therefore, higher multifunctionality in mixtures can arise through two routes (*2*, *5*, *10*, *36*). On the one hand, large niche differences combined with small competitive ability differences can promote stable coexistence and allow multiple species to contribute to ecosystem functioning (*3*). On the other hand, large competitive ability differences can increase ecosystem functioning through dominance of functionally influential species (*2*, *10*). Importantly, when multifunctionality was calculated at high thresholds, communities with greater niche differences had significantly higher multifunctionality gains (Fig. 2B). By contrast, communities with large competitive ability differences did not show greater multifunctionality gains at high thresholds (Fig. 2B). This result suggests niche differentiation is especially important in maintaining many functions at high levels. Overall, these results broadly agree with prior work and extend coexistence-functioning links beyond biomass production in multispecies communities (*3*, *5*, *10*), suggesting that niche differences can predict ecosystem multifunctionality across environmental contexts.

**Fig. 2.**
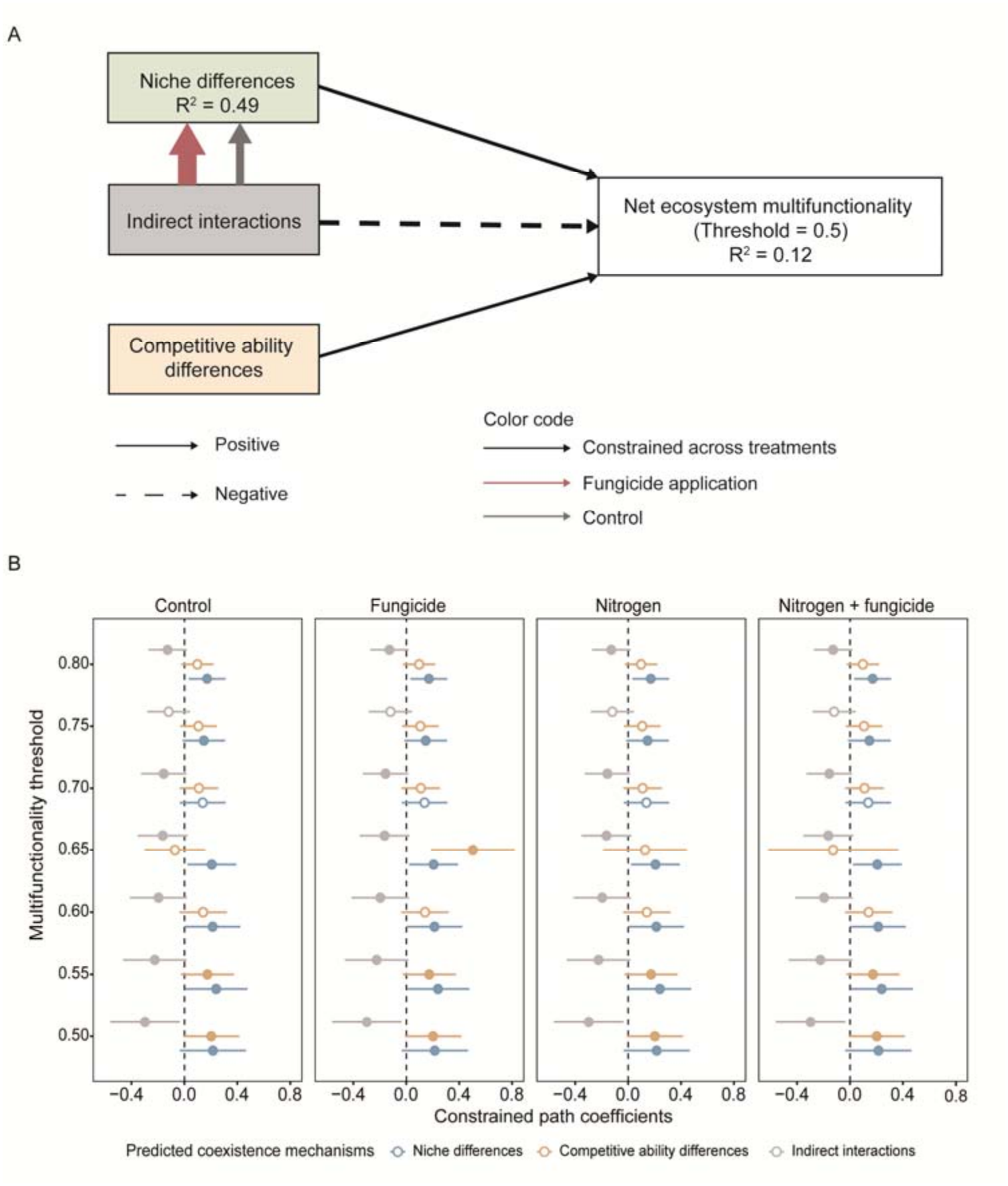
Multigroup structural equation model linking coexistence mechanisms (niche differences, competitive ability differences, and indirect interactions) and ecosystem multifunctionality. Coexistence mechanisms are calculated based on the sown composition of plots, using interaction coefficients from a phytometer experiment and multifunctionality is calculated at multiple thresholds. (A) threshold at 0.50 is shown. (B), the constrained path coefficients (± 95% confidence intervals) for effects of niche differences, competitive ability differences and indirect interactions on multifunctionality are shown across different thresholds. Open points indicate *p* ≥ 0.10 and filled points indicate *p* < 0.10. Full model details are provided in Table S1, and the model fit was adequate at each threshold (Chi-square: 2.32∼10.82, *p* = 0.45∼0.97, cfi: 1, rmsea: 0, srmr: 0.036∼0.079 across thresholds).

Indirect interactions led to neutral effects or no gain in multifunctionality in multispecies communities. This resulted from two contrasting processes. On one side, indirect interactions increased niche differences, particularly in eight-species communities (*46*), which resulted in an increase in multifunctionality in mixtures with large niche differences derived from indirect interactions (Fig. 2A). However, indirect interactions also had a negative direct effect on multifunctionality, contrary to recent studies in mesocosms (*4*, *5*). This negative direct effect was of a similar magnitude to the positive effect via niche differences, meaning both pathways cancelled each other out. With our experiment, we cannot tease apart the processes underlying these positive and negative effects, but they may be related to how indirect interactions alter functional diversity or uniqueness (*24*, *47*). Further studies are needed to better understand how common indirect interactions are and how they link to ecosystem functioning across communities.

### Direct and biomass-mediated effects of coexistence mechanisms under control treatment

To test direct coexistence-functioning links and biomass-mediated cascading effects, we then fitted separate multigroup SEMs for above- and belowground functions. Net effects on plant aboveground biomass were retained in both models because much aboveground biomass decomposes and enters the soil (*15*, *48*). As before, the net diversity effect on each function was used to explicitly quantify the functioning gain of diverse communities relative to their corresponding monocultures and to correct for the influence of particular species.

We found that coexistence mechanisms were primarily linked to aboveground functions through direct pathways rather than through biomass-mediated cascading effects (Fig. 3). Diverse communities with greater niche differences tended to have higher aboveground biomass (*p* = 0.07) and herbivory damage (*p* < 0.001), but lower foliar pathogen infection (*p* = 0.01), than expected from monocultures (Figs. 3 and S1; Table. S2). Although weaker than expected, the marginally positive association between niche differences and gain in biomass production is consistent with previous studies showing that stabilizing niche differences can promote biomass production in mixtures (*3*, *10*). Beyond resource partitioning, niche differences may also associate with differences in plant defenses or nutrient levels that are important for pathogens and herbivores (*19*). The contrasting impact of niche differences on fungal infection and invertebrate herbivory might be due to different levels of specialization in the two consumer groups. Fungal pathogens typically have narrower host ranges than invertebrate herbivores (*49*), while invertebrate herbivores are more mobile and can move to preferred plant communities (*50*). Niche differences may therefore reduce pathogen infection in mixtures because niche differentiated plants may share fewer fungal pathogens. If specialist pathogens drive negative frequency dependence, then we would expect pathogens to have fewer competent hosts in diverse, niche differentiated plant communities (i.e., dilution effects) (*51*, *52*). In contrast, generalist herbivores may benefit from feeding on plant species that differ in nutrient concentrations and secondary compounds (i.e., diet mixing or toxin dilution) (*53–55*). This could explain why communities with greater niche differences showed higher herbivory damage than the monocultures. We also found that increased aboveground biomass cascaded into higher pathogen infection in mixtures, perhaps because increased biomass altered the microclimate of our perennial plant communities by reducing temperature and increasing moisture, thereby increasing foliar pathogen abundance (*37*, *56*). Greater plant biomass may also have supported more pathogens in line with bottom-up trophic effects (*18*). However, taken together, these results suggest that direct links between niche differences and ecosystem functions dominate when considering aboveground ecosystem functions.

**Fig. 3.**
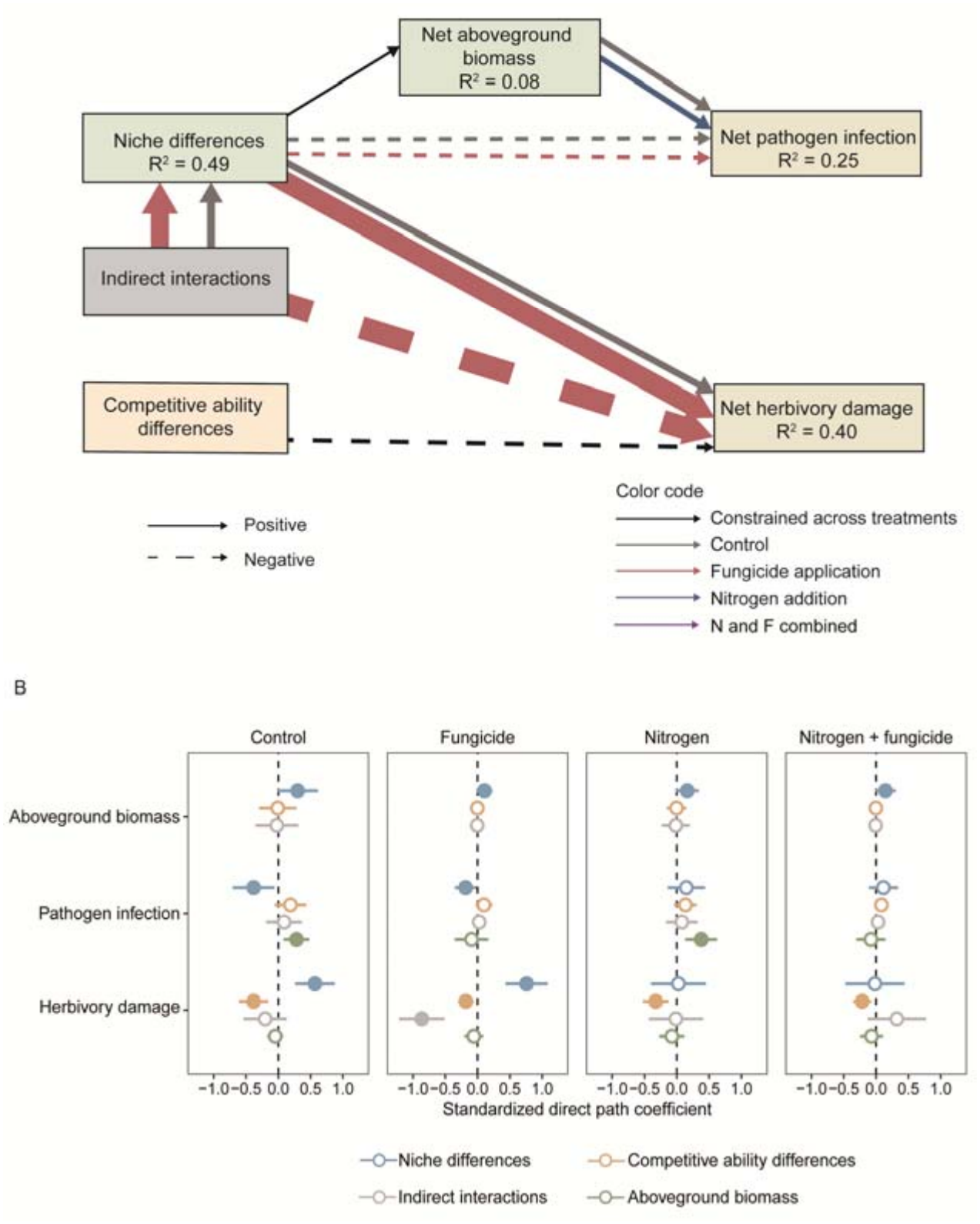
Multigroup structural equation model linking coexistence mechanisms (niche differences, competitive ability differences, and indirect interactions) and net diversity effects on aboveground functions. Coexistence mechanisms are calculated based on the sown composition of plots, using interaction coefficients from a phytometer experiment. (A), non-significant paths, covariances, and path coefficients are omitted for clarity; full model details are provided in Table S2. R² values are shown for all endogenous variables, representing the maximum observed across four treatments. Solid arrows indicate significant positive effects, and dashed arrows indicate significant negative effects (*p* < 0.10). Model fit was adequate: *p* = 0.272, CFI =0.965, RMSEA = 0.070, SRMR = 0.089. (B), the standardized effects (± 95% confidence intervals) of coexistence mechanisms on aboveground functions and the cascading effects mediated via aboveground biomass on pathogen infection and herbivory damage. Open points indicate *p* ≥ 0.10 and filled points indicate *p* < 0.10.

By contrast, none of the direct links between niche differences and belowground ecosystem functions were significant in the control treatment (Fig. 4). However, all standardized path coefficients were positive on average, except for root biomass, resulting in a positive effect across belowground functions (Fig. 4 and Table S3). Increases in aboveground biomass in mixtures resulted in increases in soil organic matter, soil acid phosphatase activity and soil respiration, but lower soil feeding activity in diverse communities (Fig. 4). In addition, higher root biomass in mixtures resulted in higher soil feeding activity but lower decomposition rate (Fig. 4). As niche differences tended to increase aboveground biomass, and indirect interactions increased root biomass in mixtures (Fig. 4 and Table S3), these results suggest that, for belowground functions, quantity-based effects through both above- and belowground biomass were dominant. We had expected that niche differentiated communities might differ more in resource quality, e.g., litter quality, and therefore that niche differences would directly affect belowground functions. There is extensive evidence that variation in resource quality, represented by functional composition (based on the fast-slow resource use strategy) (*15*) or species richness (*57*, *58*), can have larger effects on belowground food-web multifunctionality and multitrophic interactions than biomass alone. However, most belowground functions measured in our study were closely related to microbial processing of plant-derived inputs and biogeochemical cycling (except for soil feeding activity), rather than to broader belowground multi-trophic interactions such as carnivory (consumption of soil fauna) and microbivory (consumption of microbes).

**Fig. 4.**
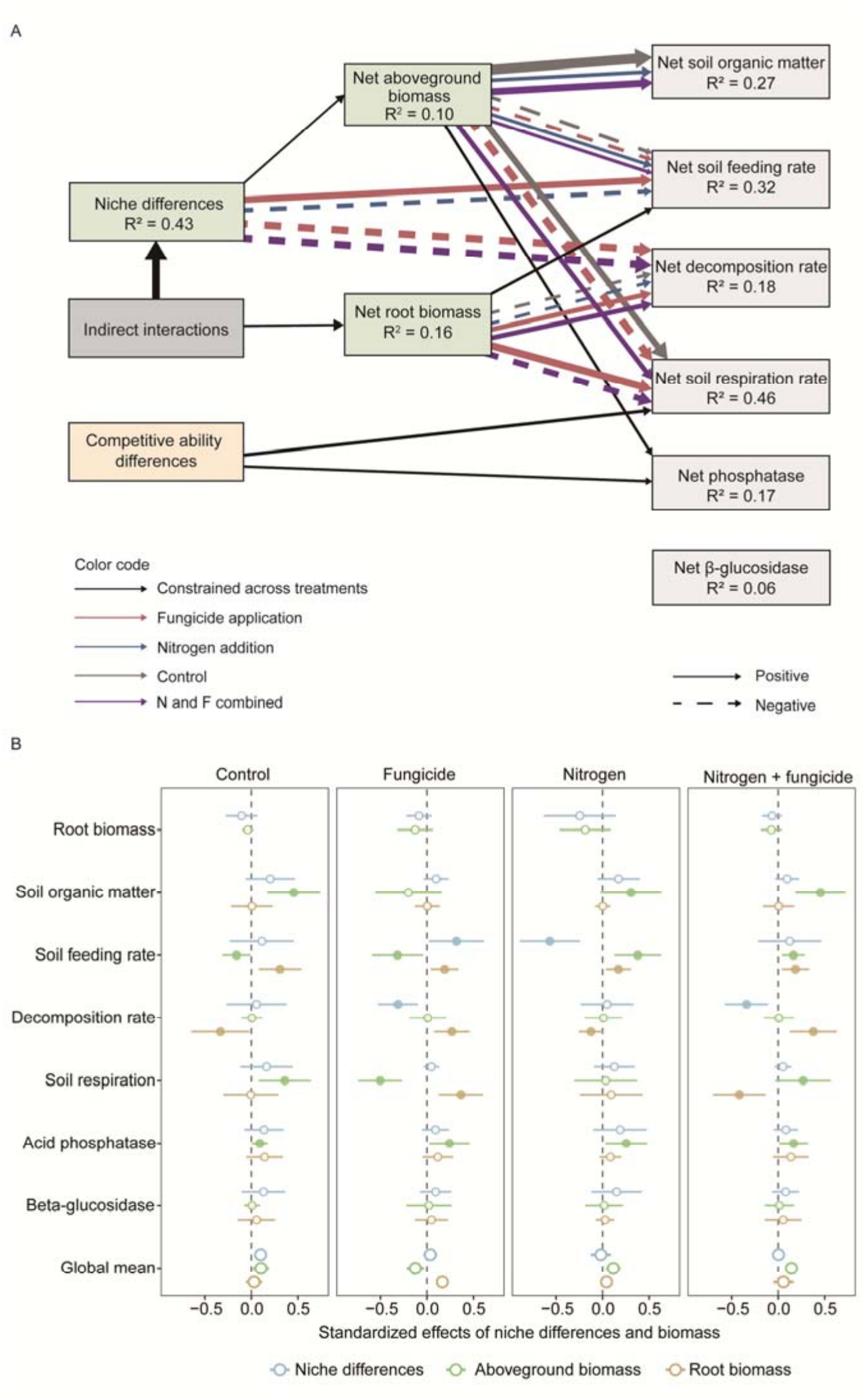
Structural equation models linking coexistence mechanisms (niche differences, competitive ability differences, and indirect interactions) and net belowground functions. Coexistence mechanisms are calculated based on the sown composition of plots, using interaction coefficients from a phytometer experiment. (A), non-significant paths, covariances, and path coefficients are omitted for clarity; full model details are provided in Table S3. R² values are shown for all endogenous variables, representing the maximum observed across four treatments. Solid arrows indicate significant positive effects, and dashed arrows indicate significant negative effects (*p* < 0.10). Model fit was adequate: *p* = 0.266, CFI = 0.936, RMSEA = 0.056, SRMR = 0.118. (B), the standardized direct effects (± 95% confidence intervals) of niche differences and niche-driven cascading effects through above- and belowground biomass on belowground functions. Open points indicate *p* ≥ 0.10 and filled points indicate *p* < 0.10. The mean standardized effects of niche differences, above- and belowground biomass across belowground functions ± SE were shown as global means.

In addition, above- and belowground biomass had opposite effects on soil feeding activity, perhaps suggesting that readily available resources from fine roots stimulate soil feeding activity more than recalcitrant aboveground plant litter inputs (*15*). In contrast, communities with higher root biomass had lower decomposition rates. This might be explained by the fact that in our experiment root biomass was highest in communities dominated by slow-growing plants (*36*), and slow-growing plants are expected to decompose more slowly because of conservative traits such as high lignin and dry matter content (*59*, *60*). The non-significant direct effects of niche differences on belowground functions may therefore suggest that these functions are shaped by multiple drivers whose effects can cancel each other out. For example, diverse communities may not increase soil food-web multifunctionality relative to corresponding monocultures when cooling effects caused by canopy packing counteract the benefits of resource mixing (*15*). In contrast to aboveground functions, belowground functions were more commonly linked to niche differences through biomass-mediated cascading effects than through direct pathways.

Apart from direct links between niche differences and functioning and those cascading effects mediated via biomass, we also found that competitive ability differences, the coexistence mechanism that can lead to competitive dominance, were directly linked to above- and belowground ecosystem functions (Figs. 3 and 4). For aboveground functions, herbivory damage was lower in diverse communities with higher competitive ability differences (Fig. 3). In our experiment, higher competitive ability differences were associated with dominance by high-biomass herb species (*38*, *39*). These dominant species may have provided associational resistance against invertebrate herbivores for competitive inferiors (*61*), thereby reducing herbivory damage in diverse communities compared to monocultures. Mixtures with higher competitive ability differences also had higher soil acid phosphatase activity and soil respiration (Figs. 4 and S2; Table S3). Soil acid phosphatase is secreted by both plant roots and soil fungi, while high soil respiration reflects high microbial, soil fauna and root activities (*62*). Our results are consistent with a recent study showing that competitively superior plant species stimulated microbial production of hydrolytic enzymes, which are extracellular enzymes that break down organic compounds, increasing the decomposition of soil organic matter in response to root-derived carbon inputs (*23*). Therefore, the dominance by highly competitive plant species may have enhanced acid phosphatase secretion and stimulated CO_2_ release (i.e., soil respiration) in mixtures. By contrast, beta-glucosidase was not explained by coexistence mechanisms, suggesting that this enzyme may be driven more strongly by abiotic conditions or microbial community composition (*63*). Together, our results for individual functions align with our multifunctionality results, suggesting that high functioning can arise through direct effects of niche differences and competitive dominance, while biomass-mediated cascading effects are more evident among belowground ecosystem functions.

### Coexistence-functioning links across environmental contexts

Although the increase in aboveground biomass in niche differentiated mixtures was consistent across treatments, nitrogen addition and fungicide application changed the effects of niche differences on the other ecosystem functions (Figs. 3 and S1). Specifically, nitrogen reversed the negative effect of niche differences on change in foliar pathogen infection and removed the positive effect of niche differences on change in herbivory damage (Figs. 3 and S1). In contrast, fungicide strengthened the positive effect of niche differences on herbivory damage (Figs. 3 and S1). Nitrogen enrichment may have weakened the negative effect of niche differences on pathogen infection by shifting mixtures towards dominance by fast-growing plant species that were more susceptible to infection (*64*). Similarly, an increase in nutrient contents may have removed differences in nutritional quality between fertilized mixtures, leading to the disappearance of the effect of niche differences on herbivory damage. Furthermore, fungicide application may have altered leaf nutrients or host availability, allowing the positive link between niche differences and herbivory damage to become more apparent (Figs. 3 and S1). Fungicide application also led to a decrease in herbivory in mixtures with stronger indirect interactions (Fig. 3), which indicates potentially complex links between networks of plant competition and multitrophic interactions (*39*). Overall, our results provide evidence that global change may disrupt multitrophic interactions in coexisting communities because the direct links between niche differences and functions related to aboveground trophic interactions are more labile across environmental contexts.

For belowground functions, the direct effects of niche differences became more evident but also more contrasting under nitrogen addition and fungicide application treatments (Figs.4 and S2). Niche differences had a negative effect on decomposition under both the fungicide and the combined nitrogen-fungicide treatments, and this pattern arose primarily because fungicide increased decomposition in mixtures with lower niche differences (Figs. 4 and S2). In our experiment, fungicide application makes competition among plant species more even and rescues competitively inferior, fast-growing species (*39*). This could potentially increase abundances of fast-growing species, particularly in mixtures with lower niche differences, which may explain why mixtures with lower niche differences had higher decomposition under fungicide application, as these fast-growing species may have increased rhizosphere microbial activity (*65*). In addition, increased aboveground herbivory in more niche differentiated communities following fungicide application may have broken down leaf tissue, making plant material more accessible to soil invertebrates and thereby promoting the positive effect of niche differences on soil feeding activity. By contrast, communities with greater niche differentiation showed lower soil feeding activity only under nitrogen addition (Figs. 4 and S2). One explanation is that nitrogen can shift species composition toward faster- and taller-growing species and hence alter both microclimate (e.g., cooling effects) (*66*) and litter quality (e.g., increased nitrogen but reduced exchangeable phosphorus and calcium) (*67*), therefore reducing feeding activities of soil invertebrates.

Across belowground functions, fungicide weakened effects mediated by aboveground biomass, leading to a negative mean cascading effect on belowground functions, but strengthened cascading effects mediated by root biomass (Figs. 4 and S3). Specifically, increases in aboveground biomass in mixtures with higher niche differences no longer promoted soil organic matter or reduced soil respiration under fungicide (Figs. 4 and S3). Conversely, increases in root biomass in mixtures cascaded into higher decomposition rates and soil respiration under fungicide application (Figs. 4 and S3). These contrasting, cascading effects on decomposition suggest that removal of foliar fungal pathogens may alter plant carbohydrate allocation between shoots and roots (*68*). Increased fine root production after pathogen reduction could have provided more readily available substrates for decomposition, thereby changing how plant biomass influences belowground functions. Nitrogen also reversed the cascading effect of aboveground biomass on soil feeding activity, from negative to positive, but did not strongly change the average cascading effect across functions compared with the control treatment (Figs. 4 and S3). Future studies should isolate the direct effects of nitrogen addition and fungicide application on the composition and activity of soil invertebrate and microbial communities and examine how these communities respond to alterations in plant litter quality, to better understand the contrasting biomass-mediated cascading effects.

For both above- and belowground functions, the links between competitive ability differences and ecosystem functions operated only through direct pathways and were stable across treatments (Figs. 3 and 4). This result suggests that ecosystem functions driven by competitive dominant species are relatively stable, unless global change drivers fundamentally change competitive asymmetries among species. Although contrary to what would be expected, our results suggest that niche-driven links and biomass-mediated cascading effects involving belowground processes are highly labile across environmental contexts, whereas links between competitive ability differences and functions are more stable.

## Conclusion

Species coexistence mechanisms and biodiversity effects on ecosystem functioning have long been conceptually linked (*2*, *69*, *70*), but direct empirical tests of these connections have only recently become possible, through the integration of coexistence theory with biodiversity experiments (*2–4*, *10*, *47*). We found that niche differences consistently led to higher ecosystem multifunctionality in mixtures. Importantly, niche differentiated communities maintained multiple functions at high levels not only because they produced more biomass than monocultures but also because they promoted other functions such as herbivory, soil respiration and soil acid phosphatase activity, likely through differences in resource quality. Such high multifunctionality was not achieved by communities with high competitive ability differences. However, we also found that many effects of niche differences on functions other than biomass changed with nitrogen enrichment or pathogen reduction. The high levels of multifunctionality promoted by niche differences may therefore be more vulnerable to global change drivers that change nutrients or trophic interactions. Many of the effects of niche differences were also mediated by biomass production, which provides a new perspective on multifunctionality by showing that high multifunctionality can be driven through cascading effects on linked functions. Although it is clear that biodiversity must affect ecosystem functioning by altering the cycling of nutrients and energy, studies have not explicitly shown how changes in plant-plant interactions result in these cascading effects on multiple different ecosystem function measures. By separating direct coexistence-functioning links from biomass-mediated cascades, our study shows how coexistence mechanisms can help explain when and why diverse communities sustain multiple ecosystem functions under environmental variation.

## Materials and methods

### The PaNDiv experiment

The PaNDiv experiment was established in Autumn 2015 in Münchenbuchsee (Bern, Switzerland). The experiment consists of 216 (2 × 2 m) plots in which different plant communities were assembled with a pool of 20 common, perennial grassland species, varying in species richness (1, 4, 8, 20 species), functional composition (fast, slow or mixed) and functional diversity, nitrogen enrichment (in the form of urea; 0, 100 kg ha^-1^ year^-1^) and foliar fungicide treatment (Score Profi by Syngenta Agro AG, 24.8 % difenoconazole and Ortiva by Syngenta Agro GmbH, 22.8 % azoxystrobin). The plots are arranged in four blocks, and all species compositions occur once per block. Each composition received the four combinations of fungicide × nitrogen, randomly allocated per block. Plots are separated by 1 m grass paths, and the whole experiment is mown twice a year, reflecting typical extensive grassland management in this area (*35*). Plots were weeded three times per year (April, July and September) to maintain the intended species compositions. A detailed description of the experimental design is available in the earlier papers (*35*, *37*).

### Ecosystem functions

We measured ten above- and belowground functions at plot level (Table 1). Aboveground, we measured biomass production, foliar fungal infection and herbivory damage on leaves. Belowground, we measured root biomass, soil respiration, extracellular enzymatic activities (beta-glucosidase and acid phosphatase), soil feeding activity, decomposition rate, and soil organic matter (SOM). These functions were related to primary production (aboveground biomass and root biomass), to transfer of energy to higher trophic levels (foliar fungal infection, herbivory damage and soil feeding activity), to microbial activity (soil respiration, beta-glucosidase and acid phosphatase), and to biogeochemical cycling (decomposition rate and soil organic matter). A detailed description of measurements of functions is presented in the supporting information (Supplementary methods). The functions used in this study were measured from 2017 to 2024, and three aboveground functions were measured from multiple years (i.e., biomass was measured annually from 2017 to 2024), while some belowground functions were measured only once (e.g., root biomass and SOM both were measured only in 2017) (see Table 1). For functions that were measured multiple times, we used the mean value per plot across multiple measurements.

### The phytometer experiment

A phytometer experiment was conducted in 2019 to estimate intra- and interspecific competition and intrinsic growth rates. We germinated seedlings with commercial seeds (UFA Samen in Switzerland and Rieger Hoffmann in Germany) in a greenhouse in Ostermundigen (Bern, Switzerland) in August 2019. Seedlings were then transplanted into neighborhoods varying in density (from no neighbors to crowded) and species composition (intra- or interspecific neighbors) under four treatments in the PaNDiv experiment. Each neighborhood was defined as a 20 cm radius around the focal phytometer plant (*25*). Two species, *Anthriscus sylvestris* (As) and *Heracleum sphondylium* (Hs), had poor germination rates and were excluded from the experiment. However, these two species also did not establish well on the PaNDiv experiment (*38*). The remaining 18 species were planted into 10 different intraspecific neighborhoods at varying densities in the corresponding monoculture plots (intraspecific competition), three interspecific neighborhoods (interspecific competition), and empty neighborhoods (no competition). In total, 4,248 phytometers were planted, of which 3,888 (91.5%) were successfully recovered and harvested in June 2020. We used this data to estimate intraspecific interaction coefficients (α_ii_), pairwise interspecific interaction coefficients (α_ij_) across treatments. and intrinsic growth rates (λ). We also measured intrinsic growth rates (λ) by planting these 18 phytometer species in extra 2 × 2 m plots (16 in total) located next to the PaNDiv experiment without competition (competitors were suppressed using woven landscape fabric covering the bara ground). In each extra plot, we planted one phytometer of each species with 20 cm apart. The 16 extra plots received the same four treatments and were maintained in the same way as the PaNDiv experiment. These estimates obtained during the peak growing season in June provided the closest temporal match for relating coexistence mechanism to ecosystem functioning, as most functions were measured around the same period. Details for the phytometer experiment and estimating competition coefficients and intrinsic growth rates are provided in the original paper (*39*).

### Data analysis Multifunctionality

Ecosystem multifunctionality was calculated using a multiple threshold approach (*43*). To explicitly measure the gain in functioning for diverse communities relative to monocultures, we first calculated net diversity effects on individual functions (*44*). We calculated the net diversity effect of each function as its observed value in a mixture minus its expected value based on the corresponding monocultures. For a mixture, the expected value was calculated as the mean monoculture value of its constituent species under the same treatment. *Anthriscus sylvestris* (As) and *Heracleum sphondylium* (Hs) did not establish well on the PaNDiv experiment (*38*), therefore they were excluded from the analysis. After, we followed previous studies to calculate multifunctionality using thresholds from 0.5 to 0.8 with a 0.05 interval (*36*). Multifunctionality was the proportion of functions that pass the threshold per plot. All functions were not strongly correlated with each other nor with multifunctionality (Fig S4).

### Coexistence in multispecies communities

We applied key concepts from the approach of structural stability to quantify coexistence mechanism per plot based on its sown species composition, including structural niche differences (Ω), competitive ability differences (θ), and the overall importance of indirect interactions (D) (*40–42*). In this approach, structural niche differences (Ω) reflect the size of the feasibility domain, which is a metric account for all sources of variation promoting coexistence. It is calculated via the interaction matrix including intra- and interspecific coefficients obtained from the phytometer experiment. It has the same effect on coexistence as for the case of two competing species in classical approaches of coexistence theory (*6*). Briefly, the feasibility domain indicates the range of intrinsic growth rates compatible with persistence (positive abundances) of all species within the community. Conversely, competitive ability differences (θ) measure the deviation of intrinsic growth rates from the feasibility domain’s centroid, and it can therefore be seen as the competitive ability differences between species. Coexistence occurs when niche differences (Ω) exceed fitness differences (θ). The metric reflected by D is called community-pair differential (D, indicated as Δ in the original paper) (*40*), measuring the degree to which coexistence is more or less easily obtained with the inclusion of indirect interactions. It ranges from −1 to 1, and the higher the positive values indicate the greater positive effect of indirect interactions on promoting opportunities for species to coexist (greater feasibility domain).

We computed all these three coexistence mechanisms, structural niche differences, competitive ability differences, and community-pair differential, for each 4 and 8 species community based on the sown species composition of the plot. The 20 species plots were excluded because they all have the same sown species composition, and therefore we have no variation in coexistence mechanisms between 20 species plots with the same treatment. In each case we used the interaction matrix for the sown species from the corresponding N ◊ F treatment and season. In our study, although competition was prevalent, facilitation was observed only for a few fast-growing species (*39*). Because facilitative effects were minor and including facilitation no longer predicted species persistence in simulations in our experiment (*46*), we decided to estimate coexistence mechanisms without facilitation (positive interactions were replaced with randomly generated negative values that were extremely close to 0) to test links between coexistence mechanisms and multiple ecosystem functions.

To enable comparison of coexistence mechanisms across all 4 and 8 species communities, we developed a null model to estimate expected structural niche differences, competitive ability differences, and community-pair differential for each community based on its sown composition. This model randomly shuffled species identities in the matrices of intrinsic growth rates and competition coefficients, under a given treatment. We ensured species identities remained consistent between the two matrices, which preserved the inherent connection between competition coefficients and intrinsic growth rates. We conducted 99 randomizations per community, recalculating structural niche differences, competitive ability differences, and community-pair differential based on randomized metrics. We then calculated standardized structural niche differences, competitive ability differences, and community-pair differential per plot, using mean and standard deviation of expected values: This allowed us to calculate whether observed coexistence mechanisms were higher or lower than expected for that number of species and therefore to compare values across communities differing in species number.

### Linking coexistence mechanisms to ecosystem multifunctionality and individual above- and belowground functions

To test whether stably coexisting communities deliver higher multifunctionality, as well as above- and belowground functions, we applied multigroup structural equation models (SEMs) across nitrogen ◊ fungicide treatments. For ecosystem multifunctionality, we tested whether coexistence mechanisms based on the sown species composition (standardized niche and competitive ability differences, as well as standardized indirect interactions) were associated with multifunctionality across threshold levels. We then fitted separate multigroup SEMs for above- and belowground functions to reduce model complexity and determine whether coexistence mechanisms operate through different pathways above- and belowground. For aboveground functions, we tested direct associations of coexistence mechanisms with aboveground biomass, herbivory damage and pathogen infection, as well as indirect effects of coexistence mechanisms on herbivory and pathogen infection mediated by aboveground biomass. For belowground functions, we tested direct associations of coexistence mechanisms with each belowground function and indirect effects mediated by both aboveground biomass and root biomass. Because root biomass was measured only once in 2017, it was not included in the multigroup SEM for aboveground functions. Initial full SEMs for multifunctionality, above- and below-ground functions, and hypothesized causal relationships are presented in Fig. S5.

To assess whether relationships are consistent across treatments, we attempted to constrain all paths across four treatments (N × fungicide) and tested for significant reductions in model fit using chi-square likelihood ratio tests. This meant we compared the model in which each coefficient was estimated separately across groups with models in which it was constrained to be equal across groups We ranked paths by the p-values from these initial single-path comparisons, from largest to smallest, and considered constraints sequentially in that order. At each step, we retained a constraint (an equal path coefficient across groups) if it did not significantly reduce model fit; otherwise, the path remained unconstrained (different path coefficients across groups) at that step. We first tested equality constraints across all four groups. For paths that could not be constrained across all groups, we then tested whether coefficients could be constrained between nitrogen addition (with or without N) or between fungicide application (with or without fungicide application). For each final multigroup SEM, we extracted standardized path coefficients linking coexistence mechanisms and biomass to individual ecosystem functions. To summarize the overall direction and magnitude of these relationships across functions, we calculated the mean standardized path coefficients for each coexistence mechanism and biomass variable within each environmental context, giving each function equal weight. All analyses were conducted in R using the “lavaan” package for multigroup SEMs (*71*).

## Acknowledgements

We thank the whole PaNDiv team, especially Sylvain Chartier, Mervi Laitinen, and all the helpers who contributed to the maintenance and data collection of both the phytometer and biodiversity-functioning experiments. We thank Dr. James B Grace for the comments on our structural equation models and manuscript.

## Funding

PaNDiv was funded by the Swiss National Science Foundation (Awards 31003A_160212, 310030_185260 and 310030_215442).

## Author contributions

N.A.P., S.L.C. and E.A. designed and set up the PaNDiv Experiment.

E.A. and O.G. conceptualized the project. X.L., C.D., O.G. and E.A. contributed to the methodology. C.D., S.L.C., N.A.P., H.V., T.M., T.Z.N., L.C.N. and N.I.M. collected the data.

X.L. analyzed the data prepared the figures and wrote the first manuscript. All authors contributed to interpreting the results and revising the manuscript.

## Competing interests

The authors declare that they have no competing interests.

## Data, code, and materials availability

interaction coefficients are available at https://doi.org/10.5061/dryad.ncjsxkt34. Some data on ecosystem functioning are available at https://doi.org/10.5061/dryad.dbrv15f3j. All data and R code is available in a public GitHub repository at: https://github.com/XiangyuLiu2011/Plant-species-coexistence-and-multifunctionality.

## Supplementary Materials

Figs. S1 to S5

Tables S1 to S4

Supplementary method and references

## Notes

### Competing Interest Statement

The authors have declared no competing interest.

