## Supplementary file for "Niche differences promote ecosystem multifunctionality through direct and biomass-mediated effects"

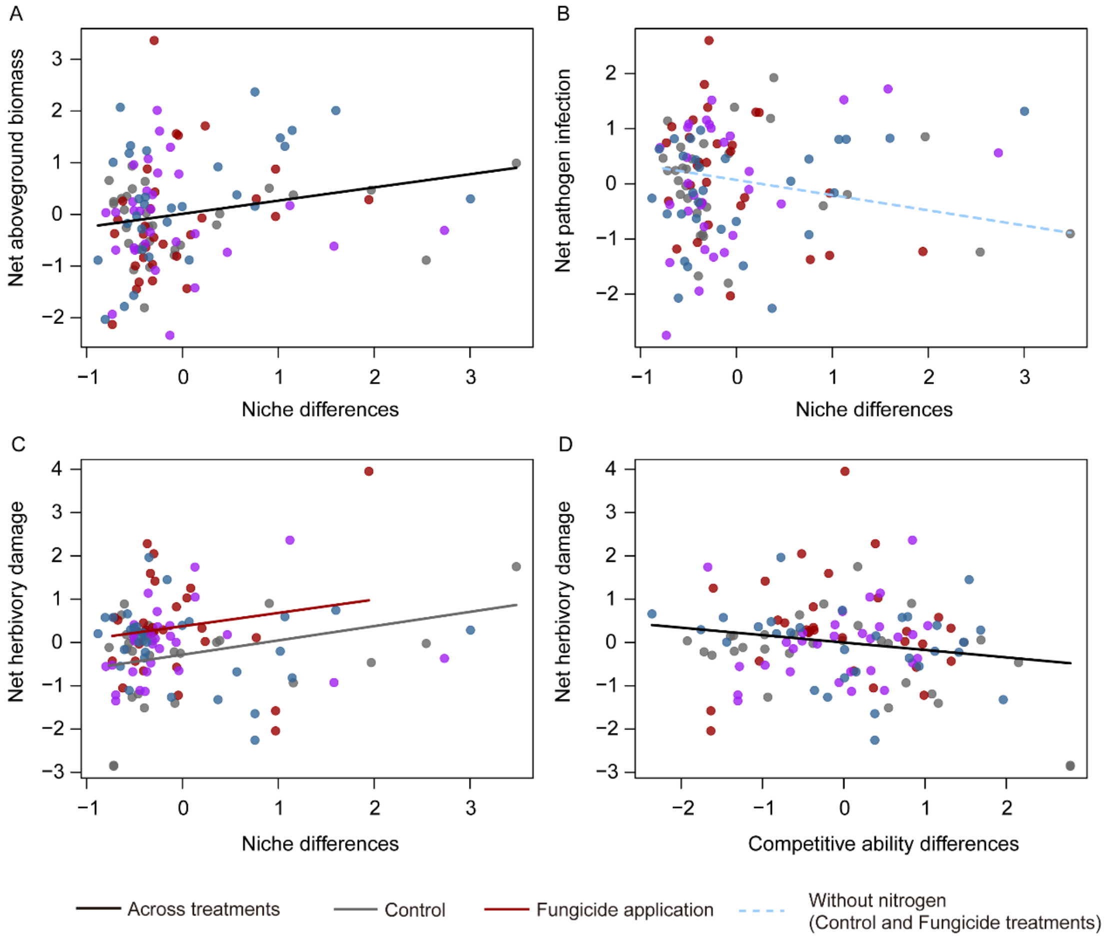


**Fig. S1** Partial regressions between coexistence mechanisms and net aboveground functions based on the structural equation model. In (A) and (D), the overall fit was shown as these paths were constrained to be the same across all four treatments in the structural equation model; In (B), net pathogen infection was lower in communities with greater niche differences without nitrogen addition (control and fungicide treatments); In (C), net herbivory damage was higher in communities with greater niche differences only under control and fungicide treatments.

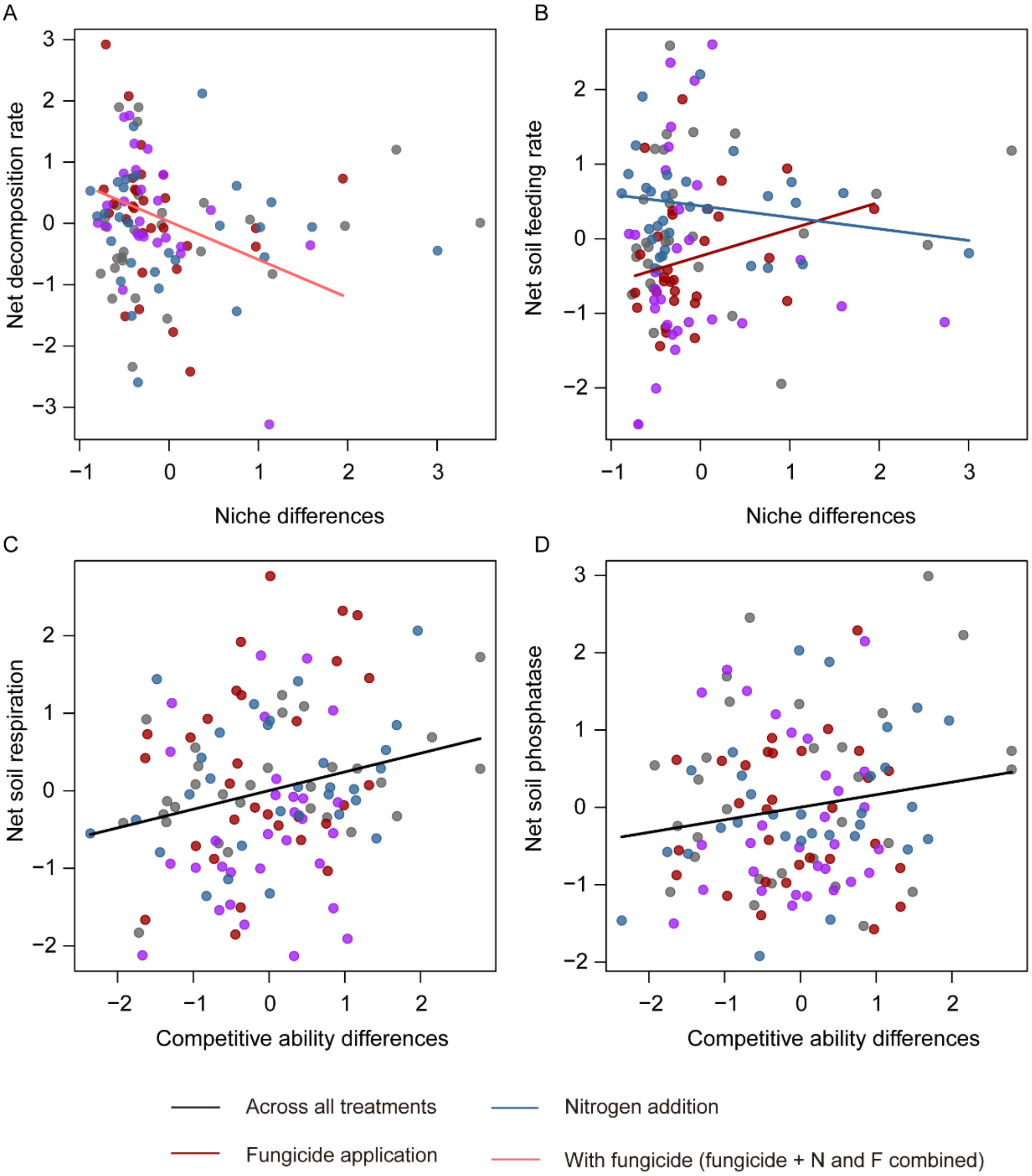


**Fig. S2** Partial regressions between coexistence mechanisms and net belowground functions based on the multigroup structural equation model. In (C) and (D) the overall fit was shown as these paths were constrained to be the same across all four treatments in the structural equation model; In (A), net decomposition rate was lower in communities with greater niche differences with fungicide application (in the fungicide application and NF combined treatments); In (B), net soil feeding rate was higher in communities with greater niche differences under fungicide but this relationship was reversed under nitrogen addition.

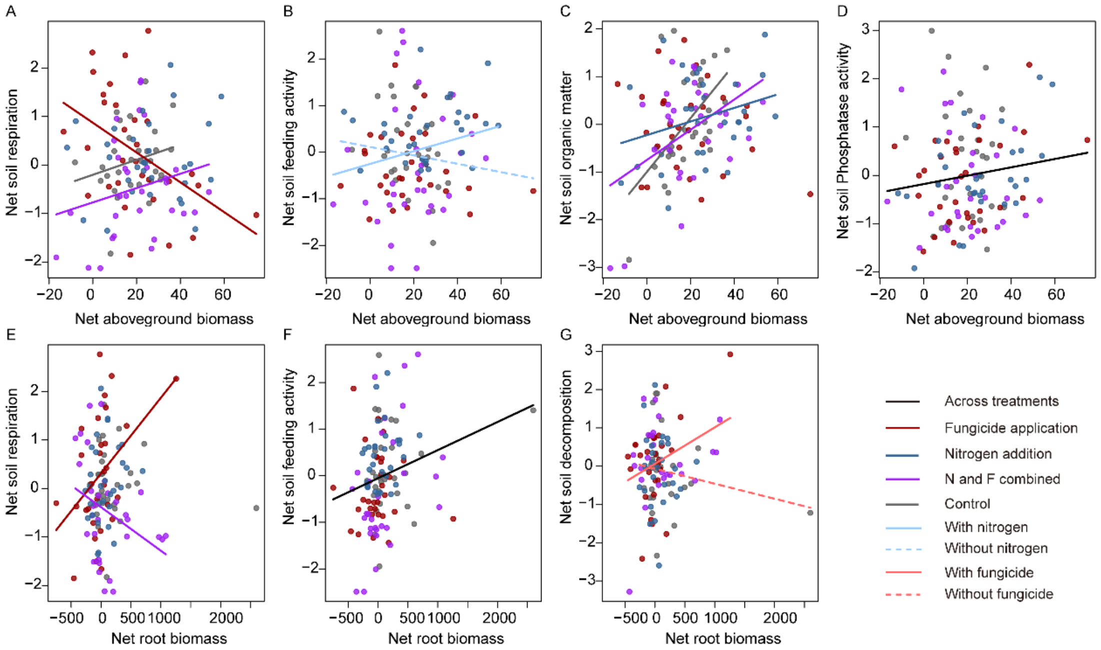


**Fig. S3** Partial regressions between net above- and belowground biomass and other belowground functions based on the structural equation model. In (D) and (F) the overall fit was shown as these paths were constrained to be the same across all four treatments in the structural equation model; In (A), both nitrogen addition canceled and fungicide reversed the cascading effect between net aboveground biomass and soil respiration; In (B), nitrogen addition shifted the negative cascading effect of net aboveground biomass on soil feeding activity from negative (in the control and fungicide treatments) to positive (in the nitrogen and NF combined treatments); In (C), fungicide canceled the positive cascading effect between net aboveground biomass and soil organic matter; In (E), net root biomass was positively associated with net soil respiration under fungicide treatment but it was opposite under the NF combined treatment; In (G), net root biomass was negatively associated with soil decomposition without fungicide application (both in the control and nitrogen addition treatments) but it was opposite when with fungicide application (both in the fungicide and NF combined treatments).

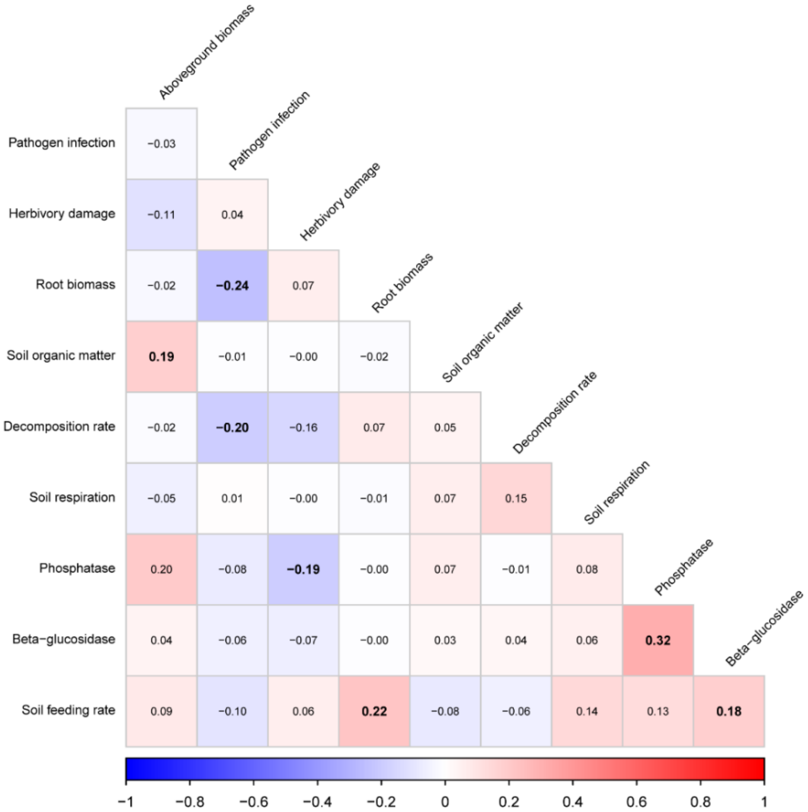


**Fig. S4** Pairwise correlations among net biodiversity effects on ecosystem functions. Pearson correlation coefficients among the net biodiversity effects of aboveground biomass, foliar pathogen infection, herbivory damage, root biomass, soil organic matter, decomposition rate, soil respiration, acid phosphatase activity, beta-glucosidase activity and soil feeding rate. Colors indicate the strength and direction of correlations, from negative correlations in blue to positive correlations in red. Values within cells show Pearson’s $r$, with significant correlation coefficients in bold. Only the lower triangle of the correlation matrix is shown.

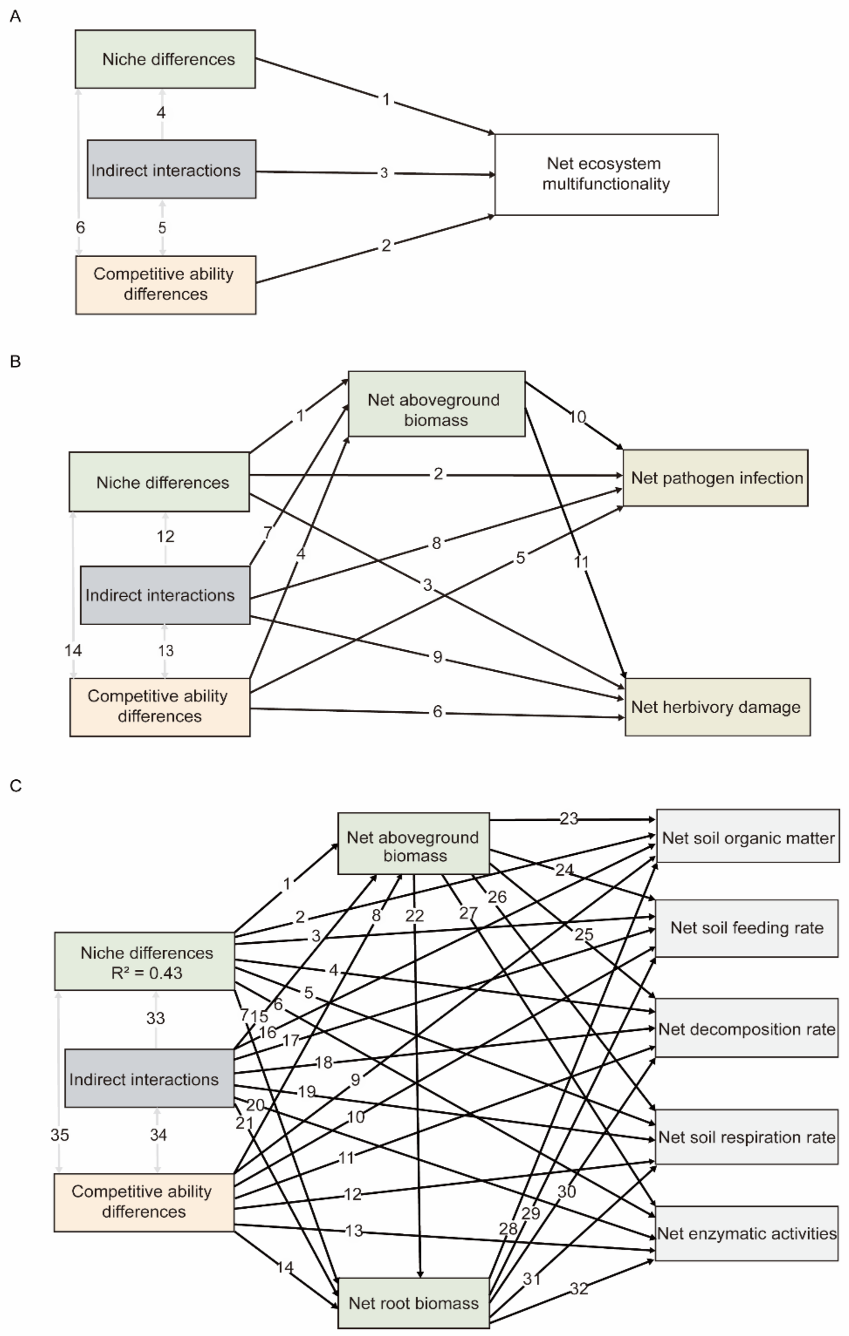


**Fig. S5** The full hypothesized structural equation models linking coexistence mechanisms in multispecies communities to ecosystem multifunctionality (A), aboveground (B) and belowground functions (C) across environmental contexts. We tested direct effects of coexistence mechanisms estimated based on sown species composition on functioning and indirect effects via biomass for individual functions above- and belowground. Coexistence mechanisms comprised standardized niche differences, competitive ability differences, and the community-pair differential used to quantify the contribution of indirect interactions. We used the net diversity effects of ten individual ecosystem functions measured in each plot and the multifunctionality gain calculated based on them (details in method). Single headed black arrows represent hypothesized directional relationships. Double headed grey arrows represent covariances, allowing associations between variables without specifying a direction of influence. The numbered paths are explained as follows: 1) Higher niche differences and/or lower competitive ability differences are expected to increase individual functions such as biomass production in diverse communities by promoting coexistence, and this will also lead to higher multifunctionality (A, 1 and 2; B, path 1 and 4; C, path 1, 8, 9 and 15). 2) Higher niche differences may allow coexistence of species that differ greatly in litter quality, phenology, defense traits or associations with natural enemies, therefore directly influence other above- and belowground functions such as consumption by aboveground consumers, decomposition and soil feeding activity etc. (B, path 2-3; C, path 2-7). 3) Competitive ability differences may shift dominance towards species with particular functional traits, disproportionately shape litter quality, root exudation, microclimate or trophic interactions, therefore directly influencing other above- and belowground functions (B, path 5-6; C, path 9-14). 4) Indirect interactions can expand conditions permitting coexistence, their contribution would be linked to niche differences (path 4, 12, 32 in A, B and C, respectively). 5) Recent studies suggest that indirect interactions can promote biomass production and multifunctionality in experimental mesocosms (path 3, 7, 15 in A, B and C, respectively). It remains unclear whether indirect interactions have direct effects on different above- and belowground functions (B, path 8-9; C, path 16-21). 6) Changes in biomass production may then cascade into other ecosystem functions because higher primary production increases carbon inputs and energy flow into above- and belowground food webs (B, path 10-11; C, path 22-27 and 28-32 through aboveground biomass and root biomass, respectively). Root biomass was included only in SEM for belowground functions, because it was measured only at one year.

**Table. S1** Results of multigroup structural equation model linking coexistence mechanisms to net ecosystem multifunctionality across different thresholds. Correlations among coexistence mechanisms are reported as standardized estimates. Residual correlations represent associations remaining after accounting for all directed paths in the SEM. For paths constrained to be equal across all four treatments, only the control treatment estimate is shown, as it is the same for other treatments. For paths constrained to be equal between treatments (with and without nitrogen or with and without fungicide), one estimate is shown for each constrained treatment. While when paths failed to be constrained across treatments, all four treatment-specific estimates are shown. Ranges of model fit statistics were Chi-square: 2.32~10.82, $p$ = 0.45~0.97, cfi: 1, rmsea: 0, srmr: 0.036~0.079 across thresholds. Significant ($p < 0.05$) and marginally significant ($0.05 \leq p < 0.10$) coefficients are shown in bold.

| Response | Threshold | Predictor | Treatment | Constrain | Coefficient | SE | *P* value |
| --- | --- | --- | --- | --- | --- | --- | --- |
| Net multifunctionality | 0.5 | Niche differences | Control | All | **0.22** | **0.13** | **0.09** |
| | | Indirect interactions | Control | All | **-0.30** | **0.13** | **0.03** |
| | | Competitive ability differences | Control | All | **0.20** | **0.11** | **0.06** |
| | 0.55 | Niche differences | Control | All | **0.24** | **0.12** | **0.047** |
| | | differences Indirect interactions | Control | All | **-0.22** | **0.12** | **0.068** |
| | | Competitive ability differences | Control | All | **0.17** | **0.10** | **0.089** |
| | 0.60 | Niche differences | Control | All | **0.21** | **0.11** | **0.047** |
| | | differences Indirect interactions | Control | All | **-0.20** | **0.11** | **0.075** |
| | | Competitive ability differences | Control | All | 0.14 | 0.10 | 0.12 |
| | 0.65 | Niche differences | Control | All | **0.21** | **0.09** | **0.028** |
| | | Indirect interactions | Control | All | **-0.16** | **0.10** | **0.089** |
| | | Competitive ability differences | Control | None | -0.07 | 0.12 | 0.54 |
| | | | Fungicide | | **0.50** | **0.16** | **0.002** |
| | | | Nitrogen | | 0.13 | 0.16 | 0.43 |
| | | | Combined | | -0.13 | 0.25 | 0.61 |
| | 0.70 | Niche differences | Control | All | 0.14 | 0.09 | 0.12 |
| | | Indirect interactions | Control | All | **-0.16** | **0.09** | **0.073** |
| | | Competitive ability differences | Control | All | 0.11 | 0.08 | 0.14 |
| | 0.75 | Niche differences | Control | All | **0.15** | **0.08** | **0.074** |
| | | Indirect interactions | Control | All | -0.12 | 0.08 | 0.15 |
| | | Competitive ability differences | Control | All | 0.11 | 0.07 | 0.13 |
| | 0.80 | Niche differences | Control | All | **0.17** | **0.07** | **0.016** |
| | | Indirect interactions | Control | All | **-0.13** | **0.07** | **0.086** |
| | | Competitive ability differences | Control | All | 0.10 | 0.06 | 0.12 |
| Correlations among coexistence mechanisms | Across all thresholds | Niche differences ~~ Competitive ability differences | Control | / | 0.17 | 0.24 | 0.49 |
| | | | Fungicide | / | 0.03 | 0.08 | 0.68 |
| | | | Nitrogen | / | 0.25 | 0.16 | 0.13 |
| | | | Combined | / | 0.04 | 0.07 | 0.60 |
| | Across all thresholds | Competitive ability differences ~~ Indirect interactions | Control | / | 0.40 | 0.30 | 0.19 |
| | | | Fungicide | / | **-0.14** | **0.07** | **0.06** |
| | | | Nitrogen | **/** | **0.45** | **0.27** | **0.09** |
| | | | Combined | **/** | **0.19** | **0.08** | **0.02** |

**Table. S2** Results of the final multigroup structural equation model linking coexistence mechanisms to net effect of aboveground ecosystem functions. Correlations among coexistence mechanisms and residual correlations among functions are reported as standardized estimates. Residual correlations represent associations remaining after accounting for all directed paths in the SEM. For paths constrained to be equal across all four treatments, only the control treatment estimate is shown, as it is the same for other treatments. For paths constrained to be equal between treatments (with and without nitrogen or with and without fungicide), one estimate is shown for each constrained treatment. While when paths failed to be constrained across treatments, all four treatment-specific estimates are shown. Model fit statistics were Chi-square: 30.99, $p = 0.272$, cfi: 0.965, rmsea: 0.070, srmr: 0.089. Significant ($p < 0.05$) and marginally significant ($0.05 \leq p < 0.10$) coefficients are shown in bold.

| Response | Predictor | Treatment | Constrain | Coefficient | SE | *P* value |
| --- | --- | --- | --- | --- | --- | --- |
| **Aboveground functions** | | | | | | |
| Net aboveground biomass | Niche differences | Control | All | **0.16** | **0.09** | **0.07** |
| | Indirect interactions | Control | All | -0.01 | 0.09 | 0.89 |
| | Competitive ability differences | Control | All | -0.004 | 0.08 | 0.95 |
| Net aboveground herbivory | Net aboveground biomass | Control | All | -0.06 | 0.08 | 0.44 |
| | Niche differences | Control | None | **0.41** | **0.13** | **0.001** |
| | | Fungicide | | **1.26** | **0.31** | **< 0.001** |
| | | Nitrogen | | 0.02 | 0.18 | 0.91 |
| | | Combined | | -0.02 | 0.24 | 0.94 |
| | Indirect interactions | Control | None | -0.14 | 0.12 | 0.24 |
| | | Fungicide | | **-2.35** | **0.51** | **< 0.001** |
| | | Nitrogen | | -0.01 | 0.14 | 0.95 |
| | | Combined | | 0.52 | 0.38 | 0.17 |
| | Competitive ability differences | Control | All | **-0.27** | **0.08** | **0.001** |
| Net aboveground pathogen | Net aboveground biomass | Without F | F | **0.35** | **0.12** | **0.004** |
| | | With F | | -0.09 | 0.12 | 0.49 |
| | Niche differences | Without N | N | **-0.26** | **0.12** | **0.02** |
| | | With N | | 0.14 | 0.14 | 0.32 |
| | Indirect interactions | Control | All | 0.06 | 0.09 | 0.53 |
| | Competitive ability differences | Control | All | 0.12 | 0.08 | 0.13 |
| Niche differences | Indirect interactions | Without F | F | **0.48** | **0.09** | **< 0.001** |
| | | With F | | **1.11** | **0.15** | **< 0.001** |
| Correlations among coexistence mechanisms and residual correlations among functions | Net aboveground pathogen ~~ Net aboveground herbivory | Control | / | 0.03 | 0.10 | 0.75 |
| | | Fungicide | / | 0.30 | 0.18 | 0.11 |
| | | Nitrogen | / | 0.12 | 0.13 | 0.38 |
| | | Combined | / | **0.31** | **0.17** | **0.08** |
| | Niche differences ~~ Competitive ability differences | Control | / | 0.17 | 0.24 | 0.49 |
| | | Fungicide | / | 0.03 | 0.08 | 0.68 |
| | | Nitrogen | / | 0.24 | 0.16 | 0.13 |
| | | Combined | / | 0.04 | 0.07 | 0.60 |
| | Competitive ability differences ~~ Indirect interactions | Control | / | 0.40 | 0.30 | 0.19 |
| | | Fungicide | / | **-0.14** | **0.07** | **0.06** |
| | | Nitrogen | / | 0.45 | 0.27 | 0.45 |
| | | Combined | / | **0.19** | **0.08** | **0.02** |

**Table. S3** Results of multigroup structural equation model linking coexistence mechanisms to net effect of belowground ecosystem functions. Correlations among coexistence mechanisms and residual correlations among functions are reported as standardized estimates. Residual correlations represent associations remaining after accounting for all directed paths in the SEM. For paths constrained to be equal across all four treatments, only the control treatment estimate is shown, as it is the same for other treatments. For paths constrained to be equal between treatments (with and without nitrogen or with and without fungicide), one estimate is shown for each constrained treatment. While when paths failed to be constrained across treatments, all four treatment-specific estimates are shown. Model fit statistics were Chi-square: 107.37, $p = 0.266$, cfi: 0.936, rmsea: 0.056, srmr: 0.118. Significant ($p < 0.05$) and marginally significant ($0.05 \leq p < 0.10$) coefficients are shown in bold.

| Response | Predictor | Treatment | Constrain | Coefficient | SE | *P* value |
| --- | --- | --- | --- | --- | --- | --- |
| **Belowground functions** | | | | | | |
| Net aboveground biomass | Niche differences | Control | All | **0.14** | **0.08** | **0.09** |
| | Indirect interactions | Control | All | 0.001 | 0.08 | 0.99 |
| | Competitive ability differences | Control | All | 0.004 | 0.08 | 0.96 |
| Net root biomass | Net aboveground biomass | Control | All | -0.09 | 0.07 | 0.19 |
| | Niche differences | Control | All | -0.11 | 0.09 | 0.22 |
| | Indirect interactions | Control | All | **0.17** | **0.08** | **0.03** |
| | Competitive ability differences | Control | All | 0.05 | 0.08 | 0.55 |
| Net soil respiration | Net aboveground biomass | Control | None | **0.44** | **0.19** | **0.02** |
| | | Fungicide | | **-0.53** | **0.14** | **< 0.001** |
| | | Nitrogen | | 0.03 | 0.14 | 0.85 |
| | | Combined | | **0.35** | **0.21** | **0.09** |
| | Net root biomass | Control | None | -0.003 | 0.08 | 0.97 |
| | | Fungicide | | **0.53** | **0.18** | **0.003** |
| | | Nitrogen | | 0.15 | 0.27 | 0.59 |
| | | Combined | | **-0.44** | **0.16** | **0.007** |
| | Niche differences | Control | All | 0.09 | 0.08 | 0.26 |
| | Indirect interactions | Control | All | -0.10 | 0.08 | 0.21 |
| | Competitive ability differences | Control | All | **0.23** | **0.07** | **0.001** |
| Net beta-glucosidase | Net aboveground biomass | Control | All | 0.015 | 0.09 | 0.87 |
| | Net root biomass | Control | All | 0.049 | 0.09 | 0.59 |
| | Niche differences | Control | All | 0.12 | 0.11 | 0.27 |
| | Indirect interactions | Control | All | 0.08 | 0.11 | 0.48 |
| | Competitive ability differences | Control | All | -0.03 | 0.08 | 0.71 |
| Net acid phosphatase | Net aboveground biomass | Control | All | **0.20** | **0.09** | **0.03** |
| | Net root biomass | Control | All | 0.13 | 0.09 | 0.15 |
| | Niche differences | Control | All | 0.13 | 0.10 | 0.20 |
| | Indirect interactions | Control | All | -0.12 | 0.10 | 0.20 |
| | Competitive ability differences | Control | All | **0.18** | **0.08** | **0.04** |
| Net soil organic matter | Net aboveground biomass | Control | None | **0.71** | **0.25** | **0.005** |
| | | Fungicide | | -0.16 | 0.15 | 0.28 |
| | | Nitrogen | | **0.27** | **0.16** | **0.08** |

| | | | | | | |
|---|---|---|---|---|---|---|
| | | Combined | | **0.50** | **0.16** | **0.002** |
| | Net root biomass | Control | All | 0.004 | 0.08 | 0.96 |
| | Niche differences | Control | All | 0.14 | 0.10 | 0.13 |
| | Indirect interactions | Control | All | -0.14 | 0.09 | 0.12 |
| | Competitive ability differences | Control | All | -0.04 | 0.08 | 0.62 |
| Net soil feeding activity | Net aboveground biomass | Without N | N | **-0.26** | **0.12** | **0.03** |
| | | With N | | **0.24** | **0.08** | **0.004** |
| | Net root biomass | Control | All | **0.22** | **0.08** | **0.007** |
| | Niche differences | Control | None | 0.09 | 0.13 | 0.52 |
| | | Fungicide | | **0.47** | **0.23** | **0.04** |
| | | Nitrogen | | **-0.33** | **0.10** | **0.001** |
| | | Combined | | 0.24 | 0.34 | 0.48 |
| | Indirect interactions | Control | All | 0.04 | 0.08 | 0.59 |
| | Competitive ability differences | Control | All | 0.11 | 0.07 | 0.11 |
| Net decomposition rate | Net aboveground biomass | Control | All | 0.008 | 0.10 | 0.93 |
| | Net root biomass | Without F | F | **-0.23** | **0.12** | **0.047** |
| | | With F | | **0.35** | **0.12** | **0.004** |
| | Niche differences | Without F | F | 0.04 | 0.12 | 0.74 |
| | | With F | | **-0.53** | **0.18** | **0.004** |
| | Indirect interactions | Control | All | -0.03 | 0.11 | 0.76 |
| | Competitive ability differences | Control | All | -0.03 | 0.09 | 0.74 |
| Niche differences | Indirect interactions | Control | All | **0.54** | **0.09** | **< 0.001** |
| Correlations among coexistence mechanisms and residual correlations among functions | Net soil respiration ~~ Net beta-glucosidase | Control | / | 0.10 | 0.14 | 0.47 |
| | | Fungicide | / | -0.15 | 0.15 | 0.32 |
| | | Nitrogen | / | 0.12 | 0.13 | 0.35 |
| | | Combined | / | -0.09 | 0.20 | 0.63 |
| | Net soil respiration ~~ Net Phosphatase | Control | / | -0.01 | 0.14 | 0.97 |
| | | Fungicide | / | 0.08 | 0.15 | 0.59 |
| | | Nitrogen | / | **0.20** | **0.11** | **0.07** |
| | | Combined | / | -0.12 | 0.20 | 0.54 |
| | Net soil respiration ~~ Net soil organic matter | Control | / | 0.10 | 0.09 | 0.28 |
| | | Fungicide | / | **-0.28** | **0.16** | **0.09** |
| | | Nitrogen | / | -0.02 | 0.13 | 0.86 |
| | | Combined | / | 0.08 | 0.17 | 0.65 |
| | Net soil respiration ~~ Net soil feeding activity | Control | / | 0.14 | 0.11 | 0.21 |
| | | Fungicide | / | 0.08 | 0.14 | 0.56 |
| | | Nitrogen | / | 0.09 | 0.08 | 0.28 |
| | | Combined | / | 0.37 | 0.25 | 0.14 |
| | Net soil respiration ~~ Net decomposition rate | Control | / | 0.13 | 0.11 | 0.25 |
| | | Fungicide | / | **0.29** | **0.18** | **0.098** |
| | | Nitrogen | / | -0.02 | 0.14 | 0.90 |
| | | Combined | / | 0.12 | 0.17 | 0.48 |
| | Net beta-glucosidase ~~ Net Phosphatase | Control | / | **0.94** | **0.35** | **0.006** |
| | | Fungicide | / | 0.01 | 0.14 | 0.95 |
| | | Nitrogen | / | 0.15 | 0.13 | 0.22 |
| | | Combined | / | 0.12 | 0.20 | 0.55 |
| | Net beta-glucosidase ~~ Net soil organic matter | Control | / | -0.01 | 0.19 | 0.97 |
| | | Fungicide | / | -0.17 | 0.15 | 0.25 |
| | | Nitrogen | / | -0.06 | 0.15 | 0.67 |
| | | Combined | / | 0.28 | 0.18 | 0.12 |
| | Net beta-glucosidase ~~ Net soil feeding activity | Control | / | 0.36 | 0.22 | 0.11 |
| | | Fungicide | / | -0.01 | 0.13 | 0.94 |
| | | Nitrogen | / | **0.25** | **0.10** | **0.01** |
| | | Combined | / | -0.09 | 0.24 | 0.70 |
| | Net beta-glucosidase ~~ Net decomposition rate | Control | / | -0.12 | 0.22 | 0.57 |
| | | Fungicide | / | -0.07 | 0.16 | 0.66 |
| | | Nitrogen | / | 0.11 | 0.16 | 0.50 |
| | | Combined | / | 0.27 | 0.18 | 0.13 |
| | Net Phosphatase ~~ Net soil organic matter | Control | / | -0.12 | 0.19 | 0.53 |
| | | Fungicide | / | -0.02 | 0.15 | 0.90 |
| | | Nitrogen | / | 0.04 | 0.12 | 0.78 |
| | | Combined | / | **0.36** | **0.19** | **0.05** |

| | | | | | | |
|---|---|---|---|---|---|---|
| | Net Phosphatase ~~ Net soil feeding activity | Control | / | 0.03 | 0.22 | 0.90 |
| | | Fungicide | / | 0.14 | 0.14 | 0.34 |
| | | Nitrogen | / | **0.18** | **0.08** | **0.03** |
| | | Combined | / | 0.02 | 0.25 | 0.94 |
| | Net Phosphatase ~~ Net decomposition rate | Control | / | -0.14 | 0.22 | 0.53 |
| | | Fungicide | / | 0.02 | 0.17 | 0.91 |
| | | Nitrogen | / | -0.01 | 0.13 | 0.94 |
| | | Combined | / | 0.20 | 0.18 | 0.27 |
| | Net soil organic matter ~~ Net soil feeding activity | Control | / | 0.05 | 0.14 | 0.73 |
| | | Fungicide | / | -0.15 | 0.15 | 0.32 |
| | | Nitrogen | / | -0.08 | 0.09 | 0.40 |
| | | Combined | / | -0.24 | 0.22 | 0.26 |
| | Net soil organic matter ~~ Net decomposition rate | Control | / | 0.21 | 0.15 | 0.16 |
| | | Fungicide | / | 0.002 | 0.17 | 0.99 |
| | | Nitrogen | / | -0.13 | 0.16 | 0.40 |
| | | Combined | / | **0.26** | **0.16** | **0.09** |
| | Net soil feeding activity ~~ Net decomposition rate | Control | / | 0.04 | 0.16 | 0.80 |
| | | Fungicide | / | -0.26 | 0.17 | 0.11 |
| | | Nitrogen | / | 0.02 | 0.10 | 0.87 |
| | | Combined | / | -0.10 | 0.21 | 0.65 |
| | Niche differences ~~ Competitive ability differences | Control | / | 0.16 | 0.27 | 0.56 |
| | | Fungicide | / | 0.02 | 0.09 | 0.79 |
| | | Nitrogen | / | 0.28 | 0.17 | 0.10 |
| | | Combined | / | 0.08 | 0.08 | 0.32 |
| | Competitive ability differences ~~ Indirect interactions | Control | / | 0.39 | 0.33 | 0.23 |
| | | Fungicide | / | **-0.16** | **0.08** | **0.04** |
| | | Nitrogen | / | **0.53** | **0.29** | **0.07** |
| | | Combined | / | **0.12** | **0.06** | **0.03** |

**Table S4**. Species involved in the PaNDiv experiment. *Anthriscus sylvestris* (As) and *Heracleum sphondylium* (Hs) were not included in the phytometer experiment and were excluded from the calculation of biodiversity effects on productivity.

| Plant species (abbreviation) | Functional group | Growth form |
| --- | --- | --- |
| *Dactylis glomerata* (Dg) | Fast growing | Grasses |
| *Holcus lanatus* (Hl) | | |
| *Lolium perenne* (Lp) | | |
| *Poa trivialis* (Pt) | | |
| *Anthoxanthum odoratum* (Ao) | Slow growing | |
| *Bromus erectus* (Be) | | |
| *Festuca rubra* (Fr) | | |
| *Helictotrichon pubescens* (Hp) | | |
| *Anthriscus sylvestris* (As) | Fast growing | Herbs |
| *Crepis biennis* (Cb) | | |
| *Galium album* (Ga) | | |
| *Heracleum sphondylium* (Hs) | | |
| *Rumex acetosa* (Ra) | | |
| *Taraxacum officinale* (To) | | |
| *Achillea millefolium* (Am) | Slow growing | |
| *Centaurea jacea* (Cj) | | |
| *Daucus carota* (Dc) | | |
| *Plantago media* (Pm) | | |
| *Prunella grandiflora* (Pg) | | |
| *Salvia pratensis* (Sp) | | |

### Supplementary methods: measurements of ecosystem functions

#### Selection of functions

We measured ten ecosystem functions related to resource and energy transfer both above and belowground: above and belowground biomass production, foliar fungal pathogen infection, invertebrate herbivore damage, soil respiration, β-glucosidase and acid phosphatase activity, soil organic matter (SOM), soil feeding activity and decomposition rate. Three functions were characteristic of aboveground processes (aboveground biomass, pathogen infection and herbivore damage), and seven functions were belowground processes (belowground biomass, soil respiration, β-glucosidase, acid phosphatase, SOM, soil feeding activity and decomposition). The functions were related to primary production (above and belowground biomass), to secondary production (pathogen infection, herbivore damage and soil feeding activity), to microbial activity (soil respiration, β-glucosidase, acid phosphatase), and to biogeochemical cycling (SOM and decomposition). The functions also included measures of nutrient cycling (acid phosphatase and decomposition rate) and C cycling (soil respiration, C storage, β-glucosidase). In addition, we aimed to measure fluxes not stocks, as we were interested in the transfer rate within the ecosystem and we consider high rates of transfer and low loss rates to indicate high functioning (*1*). Two functions could be considered as stocks, i.e. belowground biomass and SOM, but they can also be seen as fluxes over several years, as they measure the difference in C stock and in belowground biomass between the end and the start of the experiment (field was ploughed for homogenization before the start of experiment). Pathogen and herbivore damage, as well as soil feeding activity, are measures of energy transfer to higher trophic levels and high levels of these therefore indicate high functioning because they mean that energy is transferred more rapidly between trophic levels and that secondary production is higher (*1*, *2*). We also consider high soil respiration as an indicator of high functioning (increased soil activity).

#### Aboveground biomass

We collected aboveground biomass twice per year, before mowing. The samples were taken by clipping plant material to 5 cm above ground level, in two quadrats of 20 cm × 50 cm located in the center of each plot. We weighed the biomass after 2 days of drying at 65°C. The plot target biomass production (i.e. of the sown species without weeds) was calculated by multiplying the percentage cover of weeds by the total biomass and subtracting this estimated weed biomass from the total weight. We first calculated total aboveground biomass per plot per year from 2017 to 2024, and the mean total aboveground biomass across 8 years was used to indicate the primary production in aboveground. To determine if the estimation was accurate, we sorted the biomass per species in June 2017 for all plots of one block. The sorted target biomass (without the weeds) was highly correlated with the estimated target biomass ($R^2 = 0.994$). The mean weed percentage was around five percent and therefore removing the weeds made little difference to the total biomass (*3*, *4*).

#### Herbivory

Herbivory was assessed annually from 2019 to 2022.

Five individuals of each target species were randomly selected from each plot and five leaves per individual were assessed for damage. Leaves were selected from the middle tier of each individual, and juvenile and senescent leaves were excluded. Total herbivory damage was the sum of recorded damage per leaf (sum of chewing, sucking, leaf mining and rasping damage based on Loranger et al. (*5*)). In this study, we calculated the sum of all damage types per leave as a measure of total herbivory damage. From these leaves we calculated the average damage per target species in a plot. We then calculated the community weighted mean total damage using this average damage per species per plot, weighted by the cover of the particular species.

#### Pathogens

Fungal infection was measured per species per plot once in October from 2017 to 2024. Ten randomly chosen individuals in the central square meter of the plots were visually screened for signs of infection and the percentage of infected individuals was recorded. If there were less than 10 individuals in the central square meter, individuals in the rest of the plot were screened. If there were fewer individuals, the percentage of infected individuals was calculated based on all individuals present. The species level infection and the percentage cover data were used to calculate a community weighted mean of fungal infection per plot averaged for both seasons.

#### Enzymatic activity

The activity of two enzymes related to carbon and phosphorus cycling, β-glucosidase and acid phosphatase, was measured in autumn 2017 and in April, May, July and August 2018. These functions give an estimate of soil microbial activity, and β-glucosidase has been shown to be a good soil health indicator. We took two soil samples per plot of 1.5 cm diameter to 20 cm depth.

The fresh samples were homogenized and sieved through 2mm meshes. In each sample, we measured the β-glucosidase and acid phosphatase enzymatic activities, following the protocol of Tabatabai (*6*). For the analysis presented here, we calculated the mean value of each enzymatic activity for all the periods sampled.

#### Belowground biomass

Root biomass was measured once in autumn 2017. We took two cores per plot to 20 cm depth (440 $cm^3$ of soil). We homogenized the two samples and used a subset of 40 g fresh soil in which we sorted out the roots. The samples were washed in 200 µm sieves and the roots sorted out with tweezers. We dried the roots at 65°C for 48 hours. We estimated soil bulk density by weighing 40g of soil from the same plot before and after drying for 24 hours at 105°C. Bulk density did not differ between the treatments. The final belowground biomass per plot is the weight of roots per g of dry soil.

#### Soil respiration

We measured overall soil respiration five times during 2018. We placed one PVC ring per plot at least a week before taking the measurements. The vegetation was clipped before starting the measures without disturbing the soil. We took two measures per plot and repeated the measures in case of large difference between the respiration rates. We took the measurements using a soil $CO_2$ flux chamber (6400-09) attached to a LI-6400XT (Li-Cor Inc.). Soil respiration varies during the day and between days. To minimise this variation, we took the measurements starting at 10 am and finishing the latest at 2 pm, as this time span is expected to provide rates representative of the mean daily respiration (*7*, *8*). We measured one block per day (54 plots), avoided humid days and kept the measurement days as close to each other as possible (max 6 days for one sampling session). The final soil respiration measure is the mean measure per plot.

#### Soil organic matter

Soil organic matter was analyzed from soil cores collected in autumn 2017. Soil cores from each plot were homogenized, sieved to remove stones and roots, and then dried at 65 °C for 48 h. 100 grams of the soil from each plot were then pyrolyzed at 550 °C to burn all organic matter. The weight difference due to the pyrolysis represented the amount of soil organic matter (*9*).

#### Soil feeding activity

Soil feeding activity was estimated using bait-lamina (*10*) in autumn 2018 and 2022. The laminas were ordered from Terra Protecta GmbH, Berlin Germany, and were filled with the standard substrate mixture, containing cellulose powder, activated charcoal and branflakes. Five strips of 16 holes with 5 mm distance between each were inserted per plot and were left for 2 weeks in the ground. Two weeks later, we scored each hole: 1 (no substrate mixture left), 0.5 (partially eaten), and 0 (still intact), and the summed score of all 16 holes was used at the plot level soil feeding activity. We used the average plot level soil feeding activity in 2018 and 2022 as the soil feeding activity.

#### Decomposition

Decomposition was measured in May 2021 using the tea bag index (*11*), following the protocol established by the project teatime4science. In each plot, a green tea and a rooibos tea bag were dried, weighted, and then buried at 8 cm depth for 80 days. The teabags were then removed, cleaned from any soil particle and roots, dried for 48 h at 60 °C and eventually weighed. Decomposition rate was then calculated by tea bag weight loss dividing the initial tea bag weight and the two values of different tea bags were then averaged to arrive at one plot level decomposition rate.
